# High resistance to fluoroquinolones and tetracyclines among poultry-borne *Campylobacter* in Bangladesh with genomic insights

**DOI:** 10.64898/2026.12.17.775037

**Authors:** Mrinmoy Bhowmik, Arnab Bala, Unusing Marma, Keya Ghosh, Mayurakshi Chowdhury, Avijit Dutta, Paritosh Kumar Biswas

**Affiliations:** Department of Livestock Services, Government of the People’s Republic of Bangladesh; Department of Microbiology and Veterinary Public Health, Faculty of Veterinary Medicine, Chattogram Veterinary and Animal Sciences University, Khulshi, Chattogram-4225, Bangladesh; One Health Institute, Chattogram Veterinary and Animal Sciences University, Khulshi, Chattogram-4225, Bangladesh; Department of Food Technology and Nutrition Science, Faculty of Biological Sciences, Noakhali Science and Technology University, Noakhali-3814, Bangladesh

**Keywords:** Antimicrobial resistance, *Campylobacter*, Chicken, Public health, Whole genome sequence

## Abstract

*Campylobacter* originating from poultry poses a significant zoonotic threat, contaminating meat during unhygienic slaughter and processing. As concern over antimicrobial resistance (AMR) grows, multidrug-resistant (MDR) *Campylobacter* poses a major public health challenge in resource-limited settings like Bangladesh. We examined cecal samples from 56 apparently healthy chickens across production systems: 41 from commercial farms and 15 from live bird markets (LBM) in Chattogram, Bangladesh. Isolates were recovered using a modified ISO 10272-1:2017 method, and genus (23S rRNA) and species-specific genes (*hipO* for *C. jejuni* and *glyA* for *C. coli*) were confirmed via multiplex PCR. Phenotypic AMR against erythromycin (E), tetracycline (TE), ciprofloxacin (CIP), and nalidixic acid (N) was assessed by the disc diffusion method, followed by whole-genome sequencing (WGS) of two *C. jejuni* isolates. The overall prevalence of *Campylobacter, C. jejuni,* and *C. coli* was 37.5%, 32.1%, and 5.4%, respectively. LBM chickens showed a higher prevalence (53.3%) than farm chickens (31.7%), with layer chickens having the highest rate (50.0%) among production types. Isolates displayed two AMR patterns: 81% were resistant to CIP, TE, and N, while 19% were resistant to CIP, TE, E, and N. Four isolates (two *C. jejuni* and two *C. coli*) were identified as MDR, supported by AMR genes detected by WGS conferring resistance to β-lactams, fluoroquinolones, and tetracyclines. PCR detected the carbapenemase-producing gene (*bla*_IMP_) in one isolate. Multilocus sequence typing (MLST) indicated novel or rare sequence types (STs), suggesting wide genetic diversity and ongoing strain evolution. The strains also carried virulence genes, including those encoding adhesion, invasion, and cytolethal distending toxins, indicating their zoonotic potential to cause human disease.

## Introduction

*Campylobacter*, especially *C. jejuni* and *C. coli*, is one of the most common causes of foodborne illness in humans, transmitted through poultry meat and other products, accounting for around 8% of diarrhea cases worldwide (1–3). As a thermotolerant commensal in the poultry intestinal tract, it commonly doesn’t cause any harm to the poultry host (4). However, it causes campylobacteriosis in humans, characterized mainly by fever, vomiting, and watery or bloody diarrhea, which can lead to infant mortality in severe cases (5). The infection is also associated with post-infectious complications, including irritable bowel syndrome, Guillain-Barré Syndrome, and Miller-Fisher syndrome (2, 5, 6).

In Bangladesh, local practices strongly influence the organism’s transmission from birds to humans. Most poultry meat is processed in live bird markets (LBMs), where slaughter and evisceration often lack basic hygiene (7), which may contaminate the meat. At home, high-risk meat handling during defeathering, evisceration, and hand-washing of meat creates opportunities for cross-contamination. Although thorough cooking at high temperatures kills *Campylobacter*, humans may contract the infection through meat handling and processing and contaminated water (8). This contrasts with formal industrial supply chains, where established companies process birds from contracted farms in their slaughterhouses and meat-processing plants, follow hygiene and biosecurity compliance, and sell frozen whole carcasses or carcass parts and value-added meat in supermarkets and outlets (9). The processing plant may spread the organism through the products, as evisceration is performed there regularly. Though regular cleaning and disinfecting of the instruments in the plants is maintained, the bacteria may not be completely removed from the instruments and other contact surfaces, as they can form “biofilm” – a protective guard in a community of multi-species of *Campylobacter* that can enable them to withstand adverse environments and regain their pathogenicity when conditions are optimal again (10).

Beyond recognized clinical diseases, the organism is also acquiring resistance to antimicrobials used in poultry, and reports document the development of multidrug resistance (MDR) in zoonotic *Campylobacter* (11, 12), complicating the treatment of infections they cause. This evolution of MDR in zoonotic bacterial pathogens of poultry origin, including *Campylobacter,* appears to be augmented due to irrational use of different antimicrobials in poultry production (13, 14). However, little is known about the AMR spectrum of zoonotic *Campylobacter* strains circulating in poultry in Bangladesh, or the probable molecular mechanisms underlying resistance inferred from whole-genome sequencing data from circulating strains. Given this background, understanding the prevalence, antimicrobial profiles, and resistance mechanisms of *Campylobacter* in the Bangladeshi poultry chain is crucial for advocating necessary improvements in practices or preventive measures. Here, we describe the prevalence of zoonotic *Campylobacter* in chickens reared on commercial farms and sold at LBMs in Bangladesh, the AMR patterns of the circulating strains, and their genomic insights.

## Materials and methods

### Samples and sampling

This study was carried out with the approval of the Experimentation/Research Ethics Committee of Chattogram Veterinary and Animal Sciences University (CVASU) (Ref. no.: CVASU/Dir(R&E)EC/2023/551-1-4). A total of 56 apparently healthy chickens of different production types and breeds were humanely euthanized via manual cervical dislocation by trained personnel in accordance with the AVMA Guidelines for the Euthanasia of Animals (15). Of the birds sacrificed, 15 were collected from LBMs and 41 from commercial farms. Each caeca sample was placed in a sterile zipper bag, then in a cool box with a generous amount of ice, and transported within 4 hours of collection to the Poultry Research and Training Center (PRTC) laboratory at Chattogram Veterinary and Animal Sciences University (CVASU), Chattogram, Bangladesh. The samples collected were preserved at - 80°C until laboratory investigation and analysis.

### Isolation and identification of *Campylobacter*

*Campylobacter* was isolated following a modified methodology of ISO 10272-1:2017 (16). Inoculum taken from a cecum was directly inoculated onto modified Charcoal Cefoperazone Deoxycholate agar (mCCDA) supplemented with tazobactam (4 mg/L) and incubated microaerophilically at 42°C for 48 hours using a CampyGen™ gas pack. Suspected colonies (grey, flat, moist, or small, dry, grey colonies) were then subcultured onto 5% blood agar and incubated under the same conditions. Genomic DNA was then extracted from pure cultures using the crude boiling method (17). A multiplex PCR was conducted targeting the genus-specific 23S rRNA gene, species-specific *hipO* gene, and the *glyA* gene for the confirmation of the growth of *Campylobacter*, *C. jejuni,* and *C. coli*, respectively (18). PCR products were electrophoresed on a 1.5% agarose gel and visualized under UV light. PCR-positive isolates were preserved at -80°C in Brain Heart Infusion broth supplemented with 50% sterile glycerol.

### Antimicrobial susceptibility testing

Antimicrobial susceptibility of all PCR-positive isolates obtained was performed using the disc diffusion method following the European Committee on Antimicrobial Susceptibility Testing Guidelines (EUCAST), 2024 (19). The following antimicrobial discs (with the amount of antimicrobial in the disc; Oxoid, UK) were used: erythromycin (E, 15 µg), tetracycline (TE, 30 µg), ciprofloxacin (CIP, 5 µg), and nalidixic acid (N, 30 µg). Interpretation of zone diameters was based on EUCAST clinical breakpoints (19). Multidrug resistance (MDR) was defined as resistance to three or more antibiotic classes (20).

### Screening for selected antimicrobial-resistance genes

All the isolates were screened by PCR for the presence of five carbapenemase-encoding genes (*bla*_NDM-1_, *bla*_KPC-1_, *bla*_OXA-48_, *bla*_IMP_, and *bla*_VIM_) and nine mobilized colistin resistance (MCR) genes (*mcr-1* to *mcr-9*) (21). Primer sequences, annealing temperatures, and cycling conditions are detailed in S1 Table.

### Whole genome sequencing and bioinformatic analysis

Two *C. jejuni* isolates representing one dry colony producer and the other a moist colony producer, hereafter named mbc1 (NCBI BioSample: SAMN44807621; Assembly: GCA_056171955.1) and mbc2 (NCBI BioSample: SAMN44807622; Assembly: GCA_056171935.1), respectively, were randomly selected for whole-genome sequencing (WGS). Genomic DNA was extracted using the DNeasy Blood and Tissue Kits (Qiagen, Hilden, Germany). Libraries were prepared following the Illumina protocol and sequenced on the Illumina NextSeq 2000 platform (Illumina, USA) at PRTC. All subsequent analyses were conducted using the ‘Galaxy Main Server’ (22). Paired-end sequenced reads were quality-trimmed using *Fastp* (Galaxy v0.24.1+galaxy0) (23) and assembled with *Shovill* (Galaxy v1.4.2+galaxy0) (24) using the SPAdes assembler. Assembly quality was assessed with *QUAST* (Galaxy v5.3.0+galaxy0) (25). Species identification and multi-locus sequence typing (MLST) were performed using *KmerFinder* v3.0.2 and *MLST* v1.0.1 on the Centre for Genomic Epidemiology platform (26). Average nucleotide identity was determined by *FastANI* v1.3 using the *C. jejuni* NCTC 11168, accession NC_002163.1 reference genome (27). *CheckM* (Galaxy v1.2.5+galaxy0) tool was used to assess completeness and contamination (28). *AMRFinderPlus* (Galaxy v3.12.8+galaxy0) (29) was used to detect antimicrobial resistance genes (ARGs). The virulence factors and plasmid replicons were identified by the *ABRicate* (Galaxy v1.0.1) tool (30) using the VFDB and PlasmidFinder databases, respectively. A 90% identity and coverage threshold was set for both screenings. All virulence-associated genes from both isolates were categorized by their functional roles in bacterial pathogenesis, as described in (31). The protein-coding sequence (CDS) of both genomes was visualized, highlighting the ARGs according to their genomic coordinates in a genome visualization tool, *Proksee* (32).

### Comparative genomics and phylogenetic analysis

A maximum-likelihood phylogenetic tree was constructed to contextualize the two *C. jejuni* isolates in a global context. Their whole-genome sequences (WGS) were compared with those of 147 publicly available food-animal and human-associated *C. jejuni* strains (SRA accessions listed in S2). Variants were called for each genome by mapping paired-end reads to the *C. jejuni* NCTC 11168, accession NC_002163.1, reference using *Snippy* (Galaxy v4.6.0+galaxy0) (33) with stringent parameters (minimum proportion for evidence = 0.9; minimum mapping quality = 60). A core-genome alignment was generated from the concatenated variants using snippy-core, and recombination was filtered out from it using *Gubbins* (Galaxy v3.2.1+galaxy0) (34). Finally, a phylogenetic tree was inferred from the filtered core-genome alignment in *IQ-TREE* (Galaxy v2.4.0+galaxy1) (35). The best-fit substitution model was selected using ModelFinder (36), and branch support was assessed with 10,000 ultrafast bootstraps (37). The pair-end reads from the 147 *C. jejuni* strains were assembled using *Shovill* (Galaxy v1.4.2+galaxy0) for downstream screening (24). The ARG screening was performed by *abriTAMR* (Galaxy v1.2.0+galaxy0) using the AMRFinderPlus database (38), and the virulence factors were identified by *ABRicate* (Galaxy v1.0.1) using the VFDB database (30, 39). A threshold of 90% identity and coverage was set for the virulence factor screening. All variant, phylogenetic analyses, and screenings were performed on the UseGalaxy Australia server (https://usegalaxy.org.au). The maximum-likelihood tree was visualized and annotated (by country, host, ARGs, and virulence factor count) using *iTOL* (40).

### Statistical analysis

All data were stored, cleaned, and encoded in an Excel spreadsheet (Microsoft Excel 2019, Microsoft Corp., USA), and statistical analyses were performed in Stata 18 (StataCorp, USA). Descriptive statistics were performed to calculate the prevalence (with 95% confidence interval (CI)) of the organism in the farm and LBM levels, and the association of the organism load and the sources (farm and LBM) was assessed by Fisher’s Exact test, where a p < 0.05 was considered to be significant.

## Results

### Prevalence of *Campylobacter*

Among the 56 cecal samples, 21 samples were PCR-positive for *Campylobacter* (37.5%; 95% CI: 24.9-51.5%). Of them, 18 were positive for *C. jejuni*, and 3 for *C. coli*. The prevalence of *Campylobacter* was higher in the birds sampled from LBMs (53.3%; 95% CI: 26.6-78.7%) compared with those sampled from the commercial farms (31.7%; 95% CI: 18.1-48.1%). Compared with the birds on the farms, higher prevalence estimates for both *C. jejuni* and *C. coli* were seen in the birds sampled from the LBM (Table 1).

**Table 1.** Prevalence of *Campylobacter* species in chickens sampled from commercial farms and live bird markets (LBMs) in Chattogram, Bangladesh.

| **Species** | **Positive No. (%) [95% CI]** | **No. (%) [95% CI] Positive in farm chicken** | **No. (%) [95% CI] Positive in LBM chicken** | **p** |
|---|---|---|---|---|
| *C. jejuni* | 18 (32.1%)<br>[20.3-46.0%] | 12 (29.3%)<br>[16.3-45.5%] | 6 (40.0%)<br>[16.3-66.7%] | 0.27 |
| *C. coli* | 3 (5.4%)<br>[1.1-14.9%] | 1 (2.4%)<br>[0.1-12.9%] | 2 (13.3%)<br>[1.7-40.5%] |  |
| Overall | 21 (37.5%)<br>[24.9-51.5%] | 13 (31.7%)<br>[18.1-48.1%] | 8 (53.3%)<br>[26.6-78.7%] | 0.41 |
| Note: CI = Confidence interval |  |  |  |  |

By chicken production type, *Campylobacter* was higher in layer chickens (50.0%; 95% CI: 11.8-88.2%) than in broilers (36.6%; 95% CI: 22.1-53.1%). Sonali (a crossbreed of Fayoumi hen and Rhode Island Red (RIR) cock) chickens were sampled, and none of them were positive for *Campylobacter*. Six of the layer chickens sampled from commercial layer farms were positive for *C. jejuni*, but none were positive for *C. coli*. A similar prevalence of *C. jejuni* was observed in broiler birds either on the farms or from the LBMs (Table 2).

**Table 2.** Prevalence of *Campylobacter* by poultry production types across commercial farms and live bird markets (LBMs) sampled in Chattogram, Bangladesh.

|  |  | **Farm (n=41)** |  | **LBM (n = 15)** |  |
| **Production type** | **No. (%) [95% CI] positive for *Campylobacter*** | **No. (%) [95% CI] positive for *C. jejuni*** | **No. (%) positive for *C. coli*** | **No. (%) [95% CI] for *C. jejuni*** | **No. (%) positive for *C. coli*** |
|---|---|---|---|---|---|
| Broiler (n=41) | 15 (36.6%) [22.1-53.1%] | 9 (81.8%) [43.5-91.7%] | 1 (100%) | 5 (83.3%) [44.2-98.1%] | 0 (0%) |
| Layer (n=6) | 3 (50.0%) [11.8-88.2%] | 3 (27.3%) [8.3-56.5%] | 0 (0%) | 0 (0%) | 0 (0%) |
| Sonali (n=9) | 3 (33.3%) [7.5-70.1%] | 0 (0%) | 0 (0%) | 1 (16.7%) [1.9-55.8%] | 2 (100%) |

Note: CI = Confidence interval

### Antimicrobial resistance in the *Campylobacter* isolates

Two distinct AMR patterns were evident in the *Campylobacter* isolates: CIP-TE-N (n = 17) and CIP-TE-E-N (n = 4) (Fig 1). The numbers of MDR *C. jejuni* and MDR *C. coli* were two each. No isolates were positive for the *mcr* gene variants; however, two isolates were detected containing one carbapenemase gene, *bla*_IMP_ – one was *C. jejuni* and the other was *C. coli*.

**Fig. 1.**
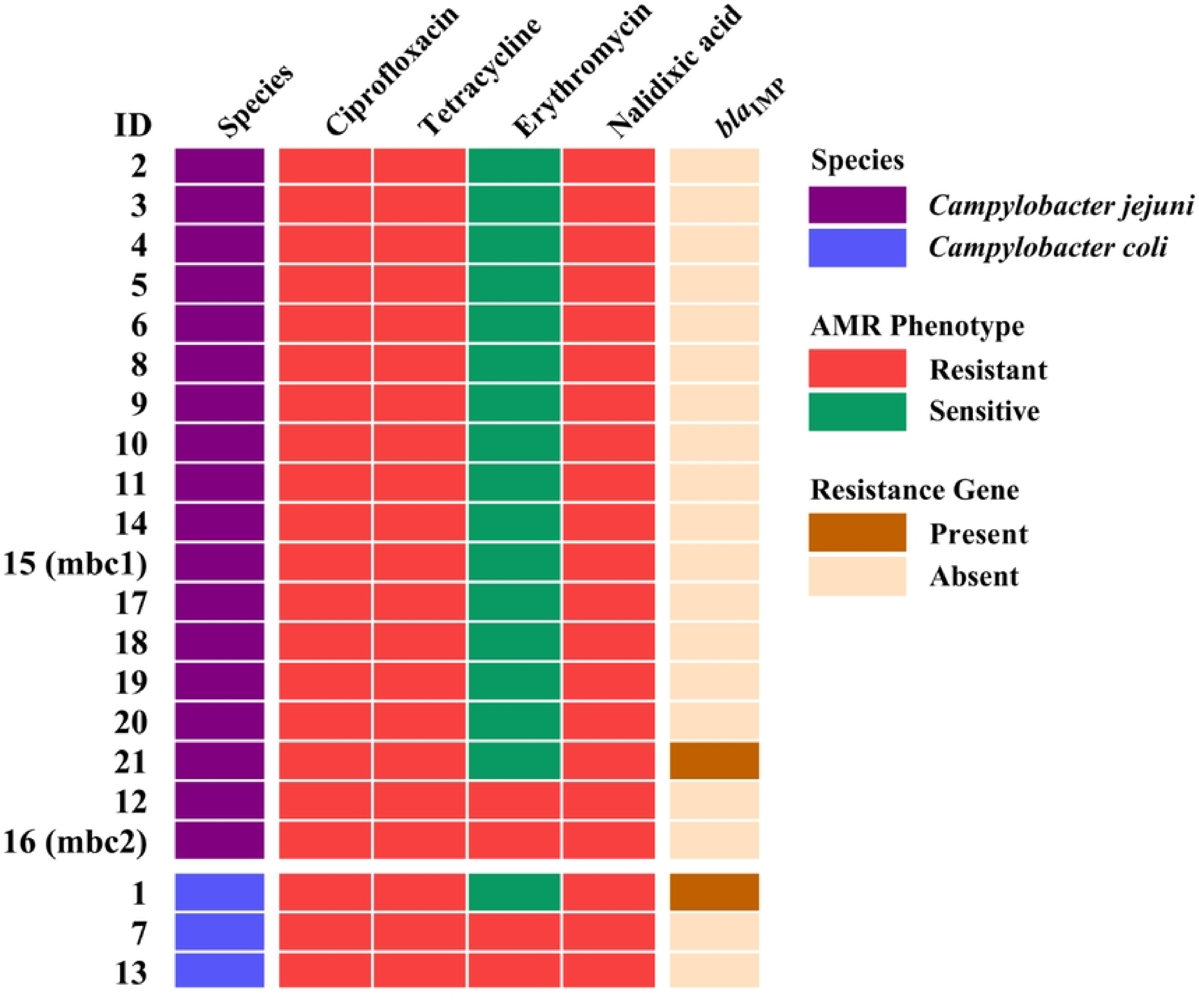
Antibiogram profiles of Campylobacter isolates from chickens on commercial farms and in live bird markets (LBMs) sampled in Chattogram, Bangladesh. Each row represents one isolate.

### *In-silico* typing and phylogenetic analysis of *Campylobacter*

WGS analysis confirmed that the two selected isolates were *C. jejuni* (S3). The MLST analysis revealed one novel or rare sequence type (ST). The mbc2 isolate was detected as ST6844. However, the mbc1 isolate revealed an allelic profile of *aspA*-9, *glnA*-25, *gltA*-5, *glyA*-53, *pgm*-4, *tkt*-541, and *uncA*-6, and its nearest match was ST12268. Compared to ST12268, the *tkt* allele differed, and the other loci were identical.

Comparative analysis of AMR determinants revealed a shared core and distinct accessory profiles. Both isolates carried the fluoroquinolone resistance-conferring mutation *gyrA*_T86I, the class D β-lactamase gene *bla*_OXA-193_, the tetracycline resistance gene *tet(O)*, and a mutation in the 50S ribosomal protein L22 coding gene *rplV*_A103V, resulting in macrolide resistance. However, the mbc1 isolate carried the aminoglycoside resistance gene cluster -*ant*(*6*)-*sat4*-*aph(3’)-IIIa*- and a multidrug-resistant efflux pump gene *cmeB* (Fig 2).

**Fig. 2.**
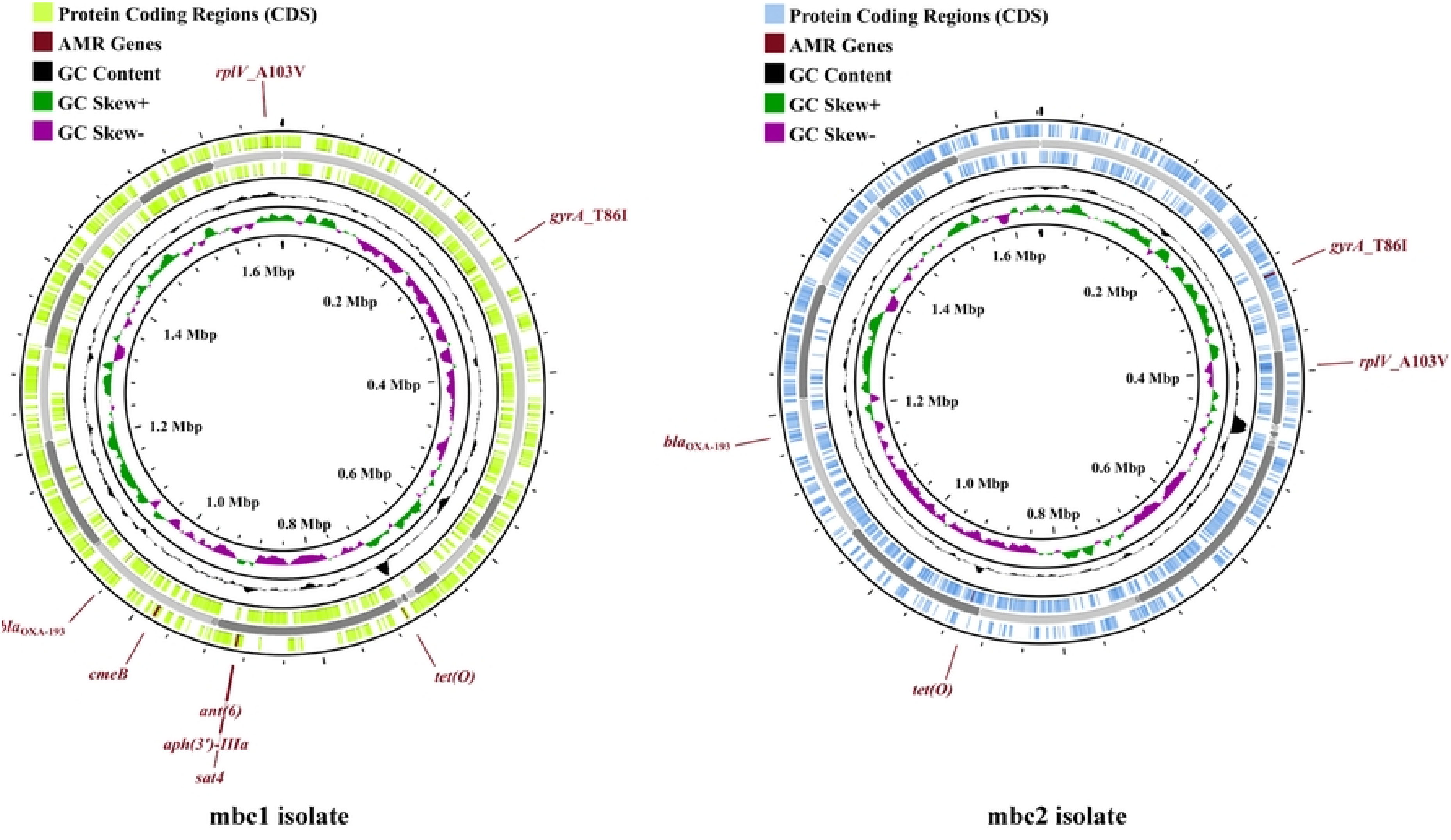
Visualization of the mbc1 and mbc2 genomes from Campylobacter isolated from chickens on commercial farms and in live bird markets (LBMs) sampled in Chattogram, Bangladesh, highlighting ARGs. From the outer to the inner rings, the map displays protein-coding sequences (CDS) on the forward (5’ to 3’) strand, genomic contigs, protein-coding sequences on the reverse (3’ to 5’) strand, a GC content graph, and GC skew. The CDS of mbc1 and mbc2 are shown in lime and light blue, respectively. ARGs are annotated in dark red with their genomic coordinates.

Additionally, both genomes contained the arsenic efflux genes *arsP* and *acr3*. A total of 95 virulence-associated genes were identified in the two isolates, of which 78 were common to both. The most abundant genes were associated with flagellar architecture and biosynthesis (Fig 3). No plasmid replicon was detected in either isolate.

**Fig. 3.**
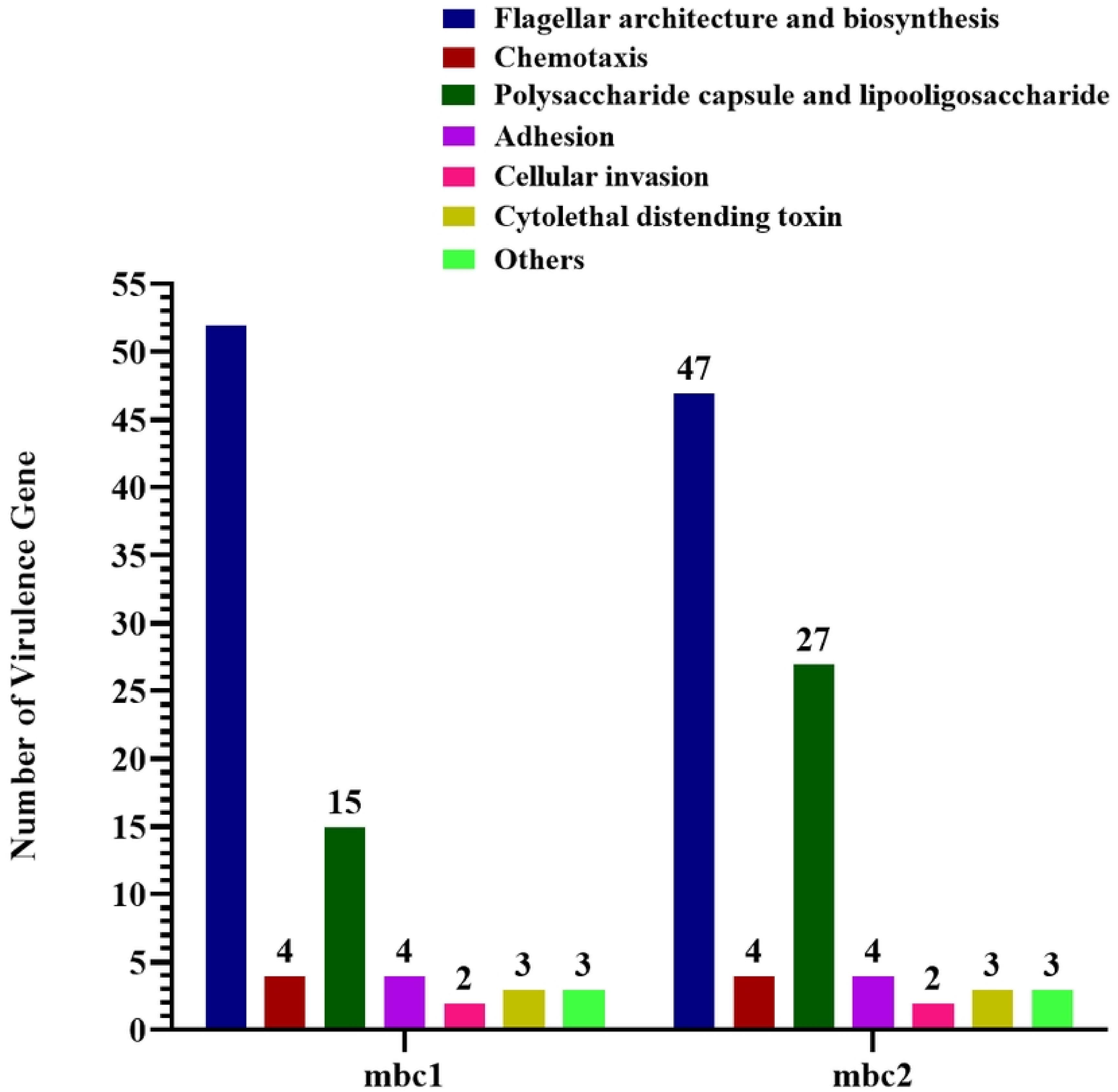
Categorization of the virulence-associated genes in mbc1 and mbc2 isolates of Campylobacter from chickens on commercial farms and in live bird markets (LBMs) sampled in Chattogram, Bangladesh.

The maximum-likelihood phylogenetic tree of *Campylobacter* showed substantial genetic diversity, dominated by global lineages such as ST-45 and ST-21 (Fig 4). Poultry-origin isolates (chicken and turkey) formed compact, well-supported clades, indicating close genetic relatedness with human-origin isolates, particularly within the ST-45 cluster. In contrast, human-origin isolates were more widely dispersed across the tree and remained genetically linked to specific reservoir sites.

**Fig. 4.**
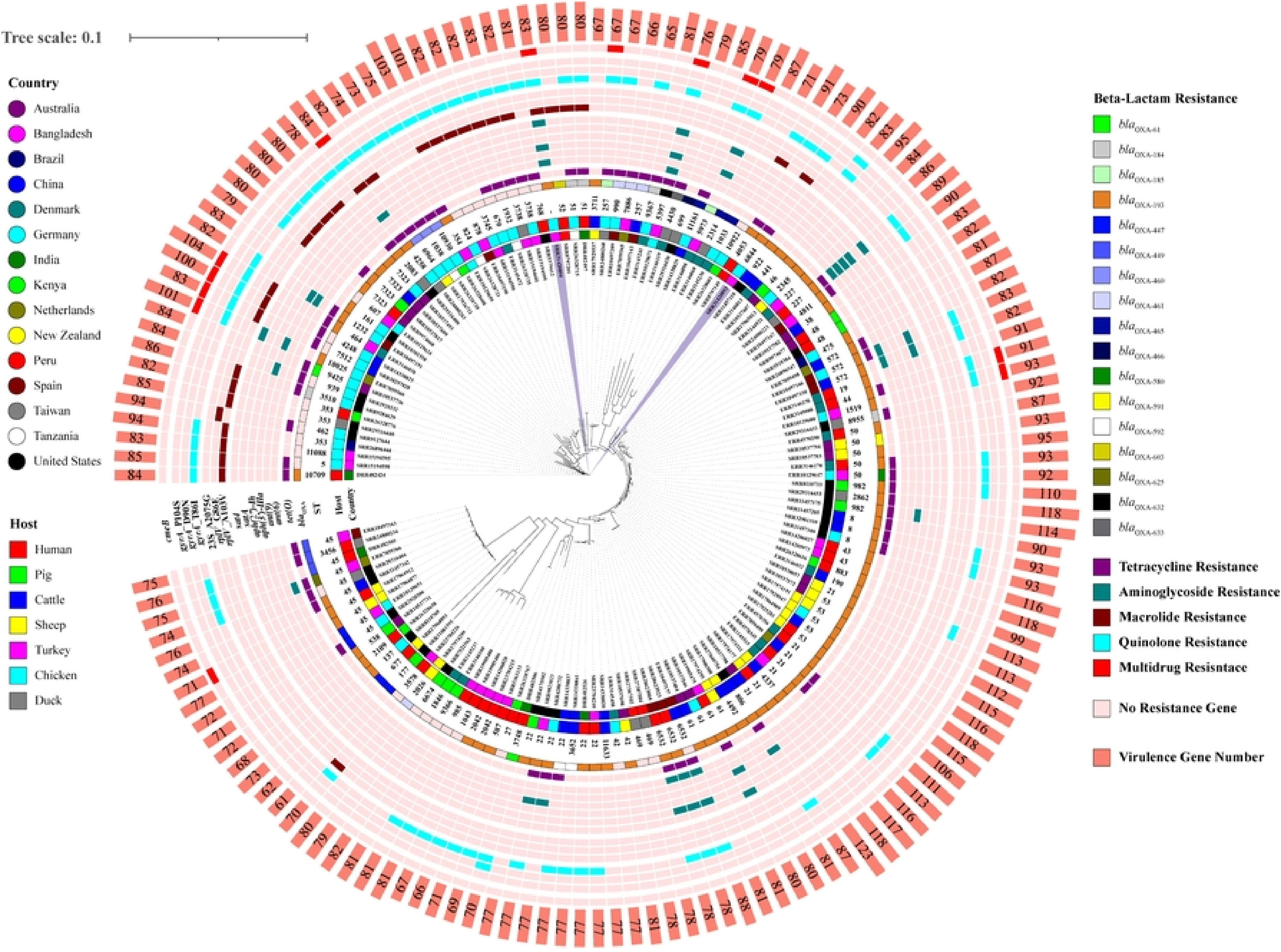
Comparison of single-nucleotide polymorphism-based maximum-likelihood phylogenetic trees for 149 Campylobacter jejuni strains. Isolates from this study are highlighted in light purple. The tree is annotated externally with source country, host, MLST, resistance genes, and total virulence factors.

AMR gene distribution was highly lineage-specific; while *bla*_OXA-61_ was common, over 20 *bla*_OXA_ variants were restricted to distinct subclades. MDR markers frequently co-occurred within poultry-origin clades and strongly correlated with high virulence gene counts (110-123 genes). In contrast, several human-origin clades showed a more restricted resistance profile, carrying predominantly only the quinolone resistance mutation *gyrA*_T86I or the tetracycline resistance determinant *tet(O)*.

## Discussion

This study found that 37.5% of chicken cecal samples were positive for *Campylobacter*. Among these, 50% were from layer chickens, while the remaining were from broiler (36.6%) and Sonali (33.3%) chickens. Because *Campylobacter* is a fastidious microorganism that requires complex, nutrient-enriched growth media and controlled microaerophilic conditions for isolation, very little is known about the prevalence of zoonotic *Campylobacter* species, such as *C. jejuni* and *C. coli*, in chickens in Bangladesh. This study focused on antimicrobial susceptibility patterns of zoonotic *Campylobacter* strains circulating in poultry in Bangladesh and the ARGs they carry or have acquired.

The prevalence of *Campylobacter* observed in this study across different chicken types aligns closely with recent studies reporting its presence in 40.5% of layer birds (41) and 24.0% of broilers (42). The status of the organism in Sonali chickens in Bangladesh, however, remained absent or scarce. A higher prevalence of the organism was found in chickens sampled from LBMs than in those from farms. This might be attributed to the convergence of birds from various species and sources at LBMs, which act as nodes within the poultry value chain (7), and poor hygiene in LBMs (43). Globally, *C. jejuni* and *C. coli* account for the vast majority of human campylobacteriosis, with *C. jejuni* constituting more than 65% of isolates in susceptible animals and birds such as chickens, ducks, and cattle (44–46), whereas *C. coli* was found more frequently in pigs (44, 47).

Two specific AMR patterns were found in the strains isolated. One cluster of the isolates was resistant to three antimicrobials (CIP-TE-N) and the other to four (CIP-TE-E-N), with somewhat similar patterns reported across the world on *Campylobacter* strains of poultry origin (48–50).

The detailed Maximum Likelihood Phylogenetic tree of two *C. jejuni* isolates in this study also revealed the presence of several AMR genes, especially *bla*_OXA-193_ for β-lactams (e.g., amoxicillin, ampicillin), *gyrA*_T86I for fluoroquinolones (e.g., ciprofloxacin), and *tet(O)* for tetracyclines, similar to some other reports (51–53). Notably, isolate mbc1 carried the *ant*(*6*)-*sat4*-*aph(3’)-IIIa* gene cluster, which confers resistance to streptomycin and kanamycin. This cluster is associated with mobile resistance, suggesting that the organism can transfer these genes to other *Campylobacter* species or human gut microbiota via plasmids or transposons (54).

Additionally, this study reported one carbapenemase gene, *bla*_IMP,_ in one *C. jejuni* isolate and one *C. coli* isolate through PCR. To the authors’ knowledge, this is the first study to report the presence of a carbapenemase gene in a *Campylobacter* strain isolated from chicken cecal samples. Previously, this gene was identified in *Campylobacter* from human isolates in Pakistan (55). Carbapenems are a potent class of broad-spectrum, β-lactam antibiotics used to treat severe or MDR bacterial infections. Because of their strength, they are typically reserved as a “last resort” treatment for hospitalized patients. They are administered intravenously or intramuscularly. The mechanism by which the *Campylobacter* strain of chicken origin gained resistance is difficult to explain, but it should be a matter of investigation to verify whether this group of antibiotics for human use is being used hiddenly in poultry in the absence of robust antimicrobial use surveillance in both the human and animal sectors in the country.

The MLST analysis in this study, using two isolates, yielded some interesting results. The nearest matches for isolates mbc1 and mbc2 were ST12268 and ST6844. ST12268 was reported as a novel ST in the global *Campylobacter* MLST pool (56), while ST6844 was not commonly found in poultry and human samples (57, 58). This finding might indicate the genetic diversity and mutation of *C. jejuni* strains circulating in chickens in Bangladesh.

Two arsenic efflux genes - *arsP* and *acr3* - were identified in both genomes, which are heavy metal resistance genes (18). These genes play a pivotal role in the persistence and dissemination of AMR through co-selection, as heavy metals used in agricultural and feed additives employ selective pressure that accelerates the maintenance of MDR bacterial lineages. Additionally, 95 virulence-associated genes were identified across the two genomes, with 74 in common. This finding is consistent with previous reports describing genes responsible for several pathological properties, such as chemotaxis, adhesion, invasion, and cytolethal distending toxins, suggesting the zoonotic potential of these poultry-borne strains to cause human disease (51, 59, 60).

In conclusion, both *C. jejuni* and *C. coli* are circulating at high prevalence in chickens on Bangladeshi farms and in LBMs. Some circulating strains were MDR. One *C. jejuni* and one *C. coli* isolate carried the *bla*_IMP_, a carbapenemase-producing gene, indicating the acquisition of resistance to carbapenem antibiotics. Evidence of novel or rare STs in the alleles was also found, suggesting ongoing evolution of the organism. The presence of virulence genes responsible for chemotaxis, adhesion, invasion, and cytolethal distending toxins in the strains investigated indicates that these strains could also cause disease in humans if transmitted through the food chain.

## Data Availability

The genome sequencing data have been submitted to NCBI under the bio project PRJNA1187855. SRA accession numbers of raw reads of two *C. jejuni* isolates are SRR31420893 and SRR31420894.

## Acknowledgements

The authors gratefully acknowledge the Poultry Research and Training Center (PRTC), Chattogram Veterinary and Animal Sciences University (CVASU), for providing technical support and laboratory facilities for this study.

## Supporting information

**S1 Table. Primer sequences, thermal profiles, and PCR reaction mixtures for the target antimicrobial resistance genes.**

**S2 Table. Accession numbers and metadata of 149 *Campylobacter jejuni* genomes used for comparative genomic analysis.** Table detailing BioProject accessions, BioSample accessions, SRA run accessions, country of origin, sample source, collection year, MLST sequence type, sequencing platform, publication year, read size, and reference citations for the 147 publicly available genomes and 2 study isolates (mbc1 and mbc2).

S3 Table. Genomic profiling of antimicrobial resistance genes and virulence factors in whole-genome sequenced *Campylobacter jejuni* isolates (mbc1 and mbc2). Table detailing ResFinder, AMRFinderPlus, and Virulence Factor Database (VFDB) screening outputs for C. jejuni isolates mbc1 (SRR31420894) and mbc2 (SRR31420893).

## Notes

### Competing Interest Statement

The authors have declared no competing interest.

